# Enzymatic footprinting of single RNA molecules

**DOI:** 10.64898/2026.12.04.771442

**Authors:** Liam Tran, Ben L. Haag, Marcus J. Viscardi, Oliver B. Nicholson, Christopher P. Lapointe, Joshua A. Arribere

## Abstract

Most eukaryotic mRNAs are translated via poly-ribosomes bound to a single mRNA, in which the number, proximity, and distribution of ribosomes affects protein production. Yet existing methods produce an incomplete picture of this reality. Here we develop Single Molecule Footprinting (SMF) of RNAs to map multiple binding events separated by hundreds of nucleotides on single RNA molecules. We leverage the highly active adenosine deaminase TadA to covalently modify a high proportion of all free adenosines on single RNAs, and then read out modification via long-read sequencing. We recover RNA accessibility information with high accuracy, as demonstrated with oligonucleotides *in vitro*, and genome-wide with ribosomal complexes assembled *in vivo*. Using SMF, we measure gene-specific translation, position ribosomes on single mRNA molecules, and also derive global parameters of translation such as ribosome density. We capture heterogeneity in ribosome positions across identical mRNA sequences, unlocking the study of poly-ribosome-bound mRNA subpopulations. RNA SMF equips researchers to study poly-ribosomes at single-mRNA and single-ribosome resolution.

## INTRODUCTION

Gene expression programs regulate single, full-length mRNA molecules. Methods to study gene expression yield a partial picture, typically produce ensembles from heavily fragmented RNAs, and lack long-range information. Preservation of binding information on single, full-length mRNA molecules would produce a more complete and physiological snapshot of expression and regulation, but would necessitate novel approaches.

For example, mRNAs are translated in cells on poly-ribosomes, or polysomes, in which multiple ribosomes translate a single mRNA. There is substantial evidence that the number, proximity, and relative positions of ribosomes within a polysome is non-random and affect the fate of the mRNAs and proteins being synthesized (*1–6*). Yet current techniques do not capture polysome information, and instead use sucrose sedimentation to approximate average ribosomes bound per gene (*7*, *8*), or use nuclease footprinting to recover many snippets of translated regions without higher order information (*9*, *10*). Nuclease footprinting additionally destroys most of the mRNA, obfuscating effects from distal regions of the mRNA that are not actively protected from nucleases (*11*). Thus, to understand the quantity and quality of proteins produced by cells, one would need a method to locate each ribosome within a polysome on individual, full-length mRNAs.

Key to a method to footprint full-length mRNAs would be a footprinting reagent that preserves the integrity of RNA. While many footprinting protocols use nucleases, prior work also shows the feasibility of footprinting nucleic acid complexes with chemicals and enzymes. Early work leveraged nucleotide reactivity with chemical probes, DMS and ethylnitrosurea, to profile DNA binding proteins (*12–14*). Chemical probes are also the basis of RNA structure probing techniques that deconvolute states from ensemble averages (*15*, *16*). Recently developed DNA footprinting methods enzymatically modify free regions of DNA and measure accessibility via modification detection on single molecules, *i.e.*, Single Molecule Footprinting (SMF) (*17*, *18*).

Similar SMF approaches at the RNA level have not been reported, though RNA accessibility can be probed with enzymes, either in bulk or via protein-enzyme tethers (*19–22*). However, the low modification rates of many editors necessitate bulk readouts and fall short of SMF.

Here, we describe SMF of RNAs. We demonstrate the feasibility of SMF using synthetic RNAs and oligonucleotides with which we recover binding events spaced by >250nts. We then footprint polysomes generated *in vivo*, and recover long-read, transcript-specific measurements of mRNA translation. We deconvolute footprinted mRNAs into translation snapshots, recover codon-specific footprints, and measure *in vivo* ribosomal distances. This work establishes the validity of SMF of RNAs.

## RESULTS

### Recovery of protected sites on single RNA molecules via enzymatic footprinting

We envisioned an RNA SMF approach that uses a highly active base editor to probe RNA accessibility (Figure 1A). Briefly, RNAs are treated with a base editor that modifies freely available nucleotides but does not modify ones bound by complexes, which we term protected. For the editor, we selected artificially evolved versions of the adenosine deaminase TadA. This enzyme deaminates single-stranded adenosines to inosines and is reported to modify >99% of adenosines in ideal contexts (*23*, *24*). Since inosine base pairs with cytosine during reverse transcription, edits and protected regions (footprints) are determined by DNA sequencing and comparison with the reference sequence.

**Figure 1:**
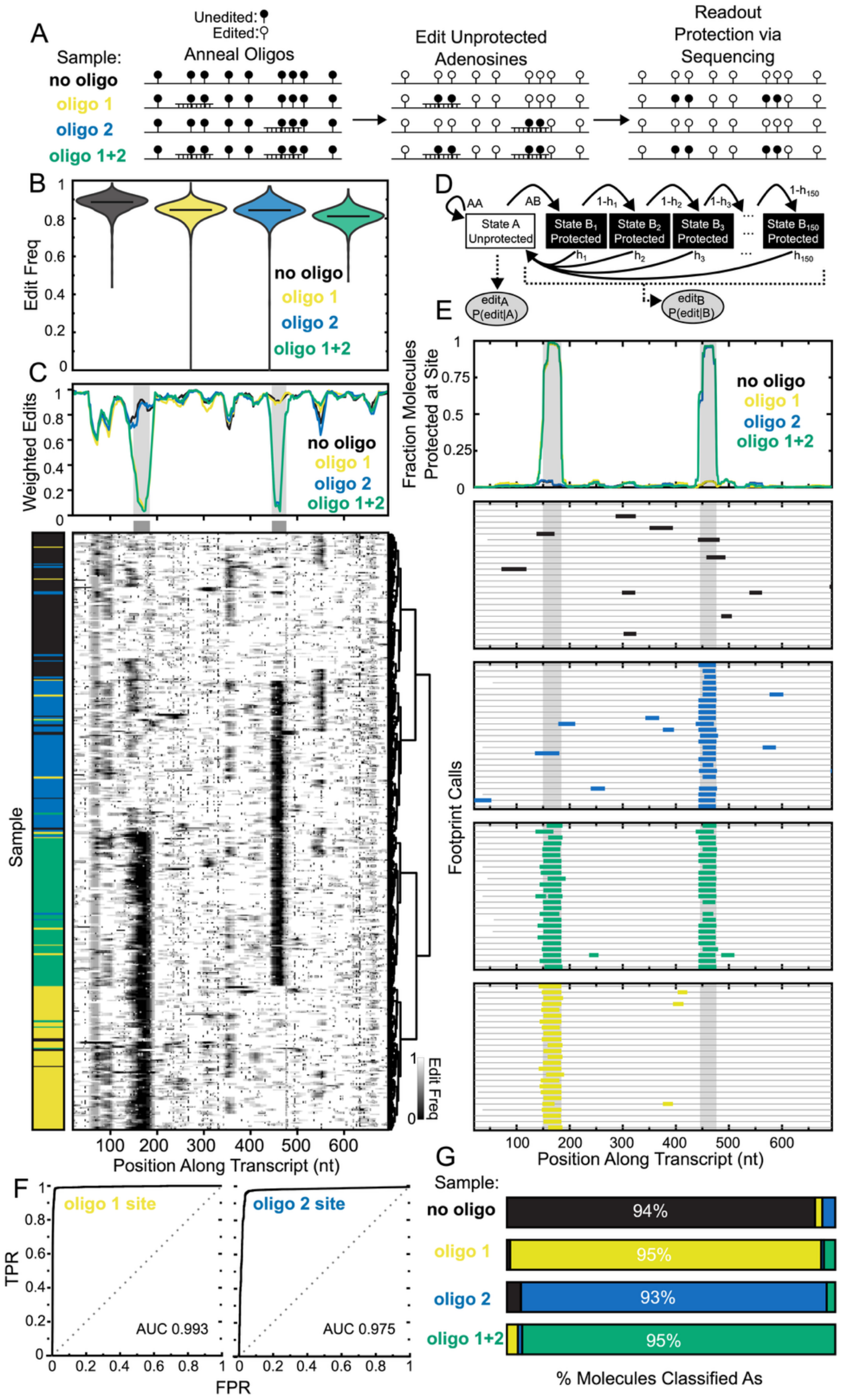
*In vitro* enzymatic footprinting and *in silico* discovery of oligonucleotide-protected regions of RNA. (A) Schematic of oligonucleotide footprinting experiment. Two oligonucleotides (oligos 1 and 2) complementary to an *in vitro* transcribed (IVT) nanoluciferase (nanoluc) RNA were omitted (black), added independently (yellow, blue), or added together (green), and the sample was treated with TadA. TadA deaminates adenosines (A) to produce inosine (I), which base-pairs with cytosine. The sample was then reverse transcribed, sequenced, and edits were identified via comparison to reference. (B) Distribution of TadA editing per molecule for each library. (C) Weighted edits were computed by normalizing by the average three-mer editing rate within each library. Editing levels were smoothened with a rolling 20 nucleotide window. Regions complementary to oligo1 and oligo2 are indicated in grey. Bottom plot shows individual reads clustered by Jensen-Shannon Distance, with edits indicated in white and nonedits indicated in black. The dendrogram for clustering is shown to the right and sample identity is shown to the left. (D) Hidden Semi-Markov Model (HSMM) for calling ribosome footprints on single molecules. HSMMs differ from traditional hidden Markov models in that they encode a hazard function that dictates the probability of exiting state B (protected) so as to model known footprint lengths. (E) Top panel depicts the fraction of protected calls from the HSMM for all reads spanning the nanoluc coding sequence. State decoding was performed using the Viterbi algorithm. Regions complementary to oligos are shaded in grey as in (C). Bottom panels show HSMM protection calls for 25 randomly sampled reads per library. Protected calls are boxes, and non-protected regions are lines. (F) Receiver Operating Characteristic (ROC) curves for Viterbi calls at each oligo annealing site, with Area Under the Curve (AUC) indicated. A read was called protected if at least half the sites on that read are called in Viterbi state B for oligo annealing positions. (G) Molecules were classified as belonging to each oligo library according to whether protection was called at neither, one, or both oligo annealing regions.

We first tested the feasibility of RNA SMF. To mimic ribosomes, which occupy about 30 nts on transcripts, we annealed two DNA oligonucleotides about 30 nts in length to distinct locations within *in vitro* transcribed nanoluciferase RNA. The resulting RNA–oligo complexes were incubated with molar excess TadA, and edits were detected following reverse transcription and single-molecule complementary DNA (cDNA) sequencing via Oxford Nanopore Technologies (ONT) (Figure 1B, S1). In the absence of complementary oligos, the average per-molecule edit efficiency (fraction of adenosines converted to inosine, edit efficiency hereafter) was 88.0 ± 4.3% (mean ± SD; median 88.6%, Figure 1B). The oligonucleotides protected their respective RNA regions from edits, as predicted (Figure 1C). A handful of regions were edited to a lower extent in all samples (Figure 1C, S2). These regions coincide with inverted repeats and lowly edited motifs (Figure S2), suggesting that they are protected due to RNA structure and TadA editing bias.

To recover binding site information on single mRNA molecules, we developed a statistical model to locate regions protected from observable A–to–I edits. The model is a Hidden Semi-Markov Model, which is an HMM with a tunable hazard function to model the length of protected regions (*25*). The HSMM uses position-specific edit efficiencies from a control sample to mitigate non-specific changes in edits due to systemic sequencing errors, TadA editing bias, and RNA structure. We call the model ProtectEd Region Caller via HSMM (PERCH) (Figure 1D, S3). PERCH accurately and specifically identified protected regions at each oligo binding site: 95% at site 1 and 93% at site 2 (Figure 1D-G). On the sample annealed with both oligos, PERCH called protected regions at both binding sites on 95% of molecules, demonstrating long-range recovery of multiple binding sites. Overall, 94% (95% CI: 92.0– 96.5%) of molecules were assigned to the correct library.

These results demonstrate accurate recovery of individual protected regions separated by >250 nts on single RNA molecules, which we hereafter refer to as footprints. The findings serve as an important proof-of-concept for mapping footprints of multiple ribosomes and other physiological complexes on single RNAs.

### Enzymatic footprinting of polysomes measures mRNA translation

We next turned our attention to footprinting translating ribosomes. To enrich for ribosome-bound mRNAs, we treated *S. cerevisiae* lysates with the translation elongation inhibitors cycloheximide (CHX) and anisomycin (ANS), which halt ribosome movement on the mRNA. We fractionated the lysate via sucrose gradients, collected the polysomes, and incubated them with TadA (Figure 2A). A portion of the cell lysate was phenol-extracted to remove ribosomes and any other bound proteins and incubated with TadA. After TadA treatment, all samples were reverse transcribed, and single cDNAs were sequenced and mapped genome-wide (Figure S4). The median edit efficiency, *i.e.*, the percent of adenosines edited per molecule, was 38% (Figure S5), which is less than in nanoluciferase experiments (88.6%, Figure 1B) and a likely consequence of the lower temperature required to stabilize yeast polysomes. Indeed, TadA was less efficient at lower temperatures (Figure S6), as noted prior (*19*, *24*). Nevertheless, edit efficiency was similar across replicates and gene-specific edit efficiencies were also reproducible (Figure S5).

**Figure 2:**
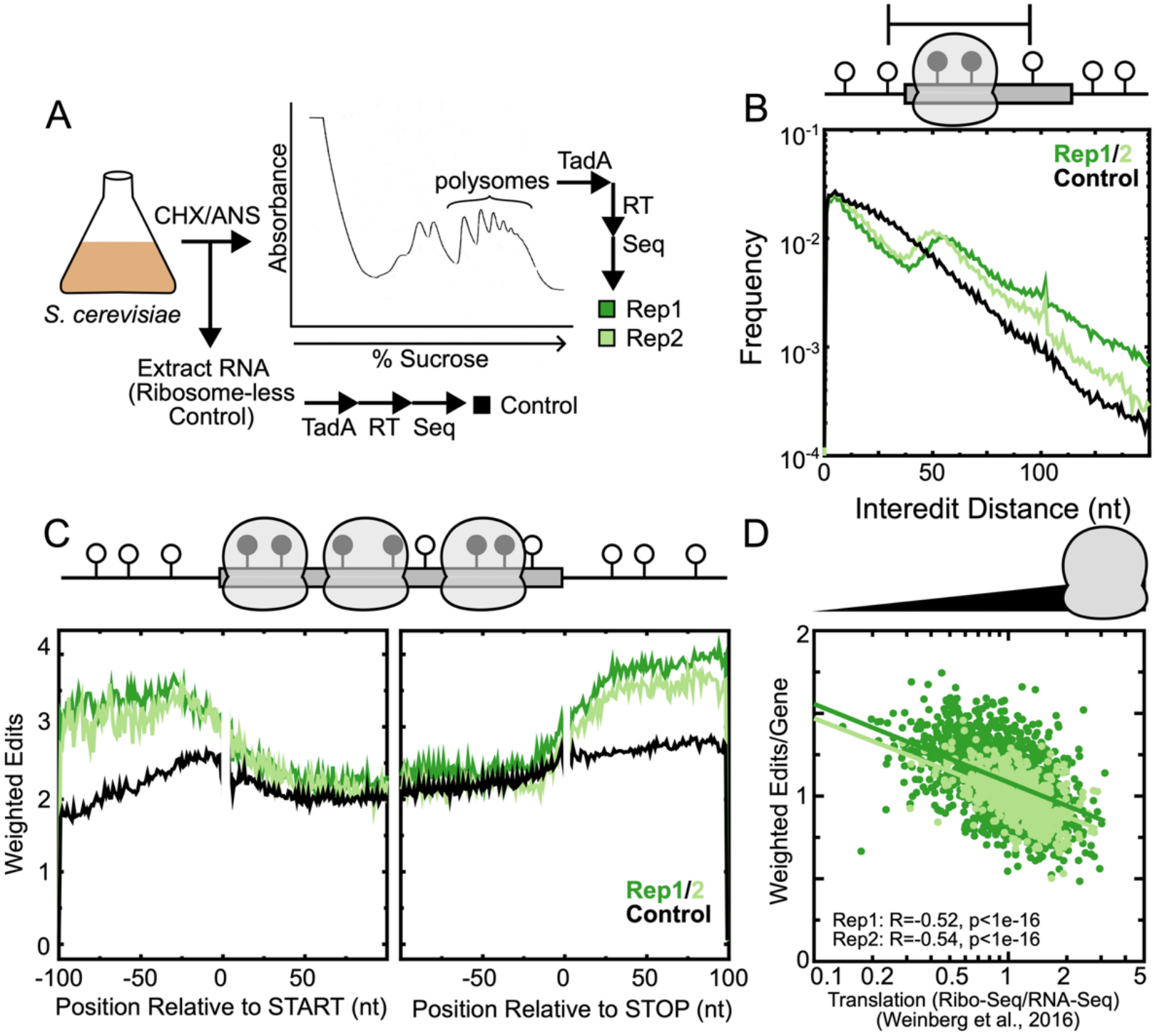
Polysome Footprinting measures translation on long reads. (A) Schematic of polysome footprinting experiment. Cells were grown in synthetic complete media lacking histidine and then harvested. The translational stabilizing drugs cycloheximide and anisomycin were added to the lysate, the lysate was fractionated via sucrose gradient, and polysomes were collected. Polysomes were then incubated with TadA, and then the RNA was extracted, reverse transcribed, and sequenced. In parallel, prior to sucrose fractionation, an aliquot of the sample was phenol extracted. This ribosome-less RNA was TadA-treated, and then the RNA extracted, reverse transcribed, and sequenced. (B) Distribution of inter-edit distances per library. See Methods. (C) Meta-ORF analysis examining the average edit frequency in a 200 nucleotide window centered on start and stop codons. Edits are normalized by global three-mer motif frequencies per library and gene-specific edit efficiency in the control library. (D) Relationship between editing and translation. An overall score of TadA editing across a gene’s coding sequence was defined (y-axis, this study), and compared to the same gene’s measure of translation via ribosome footprint profiling from a prior study (*28*). Spearman correlation analysis for the replicates is indicated.

We analyzed TadA-treated yeast polysomes and recovered three key signatures of ribosome protection.

First, polysomal samples showed a consistent 50 nt footprint. In the absence of ribosomes, all adenosines within an mRNA should be accessible for editing by TadA, and distances between edits will tend to be short. When bound, ribosomes will protect an mRNA segment from TadA, leading to larger distances between consecutive edits. We therefore computed the distribution of distances between edits on single RNAs (Figure 2B). The control sample followed the expected distribution of random lengths. Polysomal samples exhibited an enrichment of distances centered at 50 nts. This distance is larger than nuclease footprinting of ribosomes (21-30 nt) (*10*, *26*), but aligns with simulations that account for the efficiency of TadA editing and the distribution of adenosines in yeast coding sequences (Figure S7).

Second, polysomal samples showed protection of the coding sequence relative to non-translated regions (Figure 2C). Protection extended upstream of the start codon and downstream of the stop codon, as would be expected since ribosomes undergoing initiation and termination protect mRNA flanking these codons. We predicted ribosomes would be distributed throughout the coding sequence and yield detectable but incomplete protection, closely aligned with what we observed. Interestingly, we found a slight deprotection of the start codon and 3’-untranslated region (3’UTR) in the control library. This effect may be driven by differences in RNA accessibility not easily accounted for by simple motif-based corrections of TadA edit bias, such as evolutionary selection for a lack of RNA structure at the start codon (*27*). Also of note, in polysomal samples we did not observe stronger protection at start codons relative to other coding regions. This is aligned with our addition of translational inhibitors *in vitro*: while early Ribo-seq libraries showed peaks of footprints at start codons (*10*), later libraries that added inhibitors after lysis did not (*28*).

Third, RNA accessibility was correlated with an orthogonal measure of translation, ribosome footprint profiling (Ribo-seq, Figure 2D) (*10*). An mRNA bound to more ribosomes in its coding sequence should be more protected as ribosomes shield the mRNA from TadA, and an mRNA with fewer ribosomes bound should experience less protection as more of the mRNA is ribosome-free and accessible to TadA. As a measure of mRNA translation, we analyzed a publicly available Ribo-seq dataset normalized to mRNA abundance (*28*). As expected, mRNAs with high translation activity in Ribo-seq data also exhibited stronger protection, and mRNAs with low translation exhibited less protection (Figure 2D). Similar trends were absent using protection scores from untranslated regions (Figure S8). We also observed a weak but statistically significant correlation between Ribo-seq and the ribosome-less control, an effect caused by a confounding correlation between protection and coding sequence length (Figure S9A). After correction for the length effect, RNA accessibility in polysomal samples remained correlated with Ribo-seq (Figure S9B).

Taken together, we found that footprinting with base editors and long-read sequencing detects footprints consistent with ribosomes distributed along the coding sequence of intact mRNAs, with the base editing signal correlating with gold-standard ribosome profiling data.

These signatures of translation establish the feasibility of measuring ribosome locations on individual transcripts.

### Enzymatic footprinting of ribosomes captures codon-specific effects

We next assessed the resolution of our approach by analyzing samples with predictable shifts in ribosome locations. We added 3-amino-1,2,4-triazole (3AT) to yeast prior to polysome isolation (Figure 3A). 3AT inhibits histidine (His) biosynthesis, depletes histidyl tRNAs in the cell, and stalls ribosomes at His codons (*29*, *30*). After 3AT treatment, we isolated polysomes, TadA treated the samples, and sequenced the cDNA.

**Figure 3:**
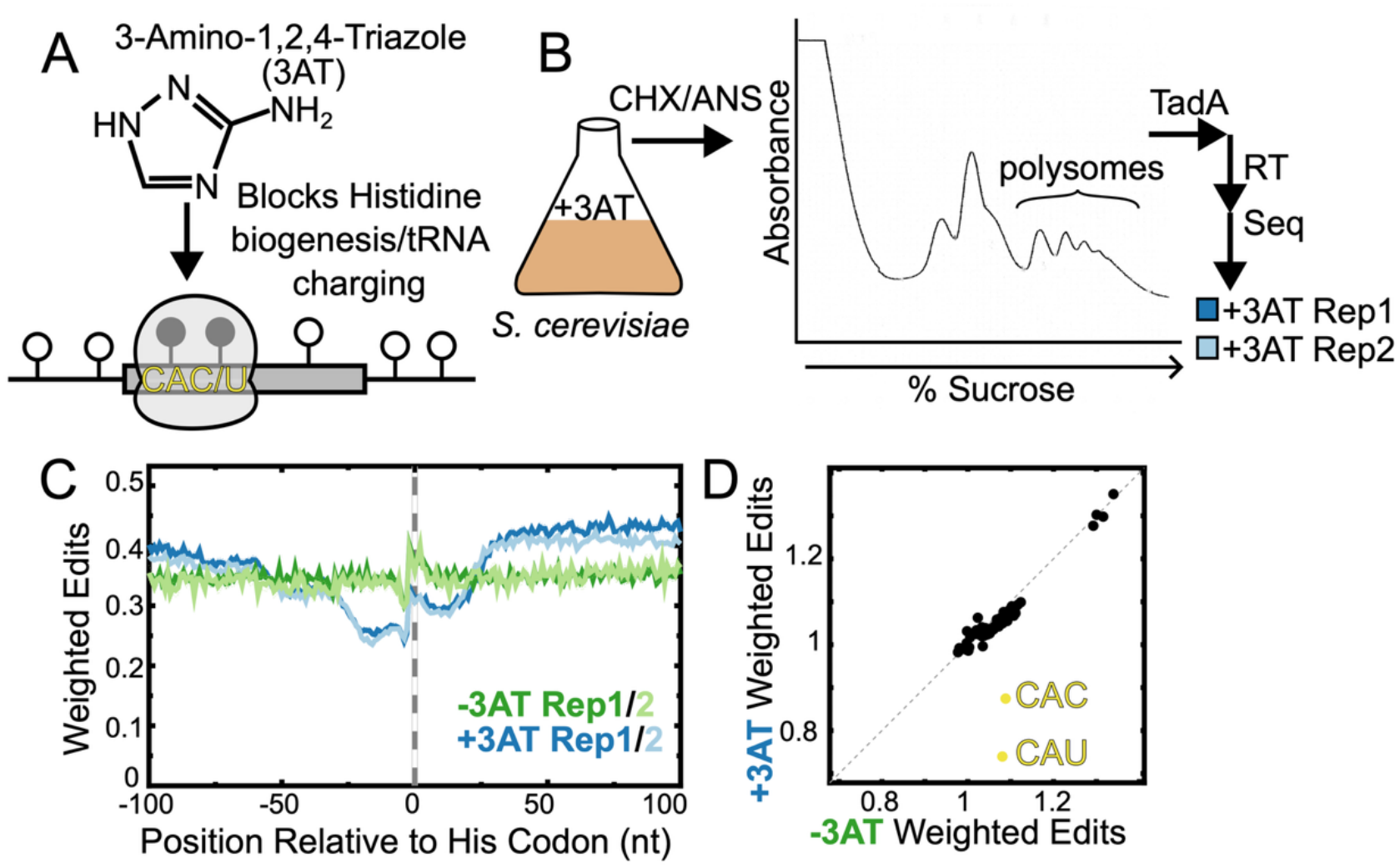
Polysome Footprinting captures codon-specific translation changes. (A) 3AT induces ribosomal stalling at histidine codons by inhibiting histidine biogenesis and tRNA charging in *S. cerevisiae*. CAC and CAU encode histidine. (B) Schematic of polysome footprinting experiment. Cells were grown in synthetic complete media lacking histidine. In mid-log phase, 3AT was added to 100mM, cells were incubated for 60’, and then harvested and processed as in Figure 2A. The experiment and all incubations were performed in parallel to the experiment shown in Figure 2. (C) Meta-codon analysis showing TadA editing in a 200 nt window centered on histidine (His) codons. Edits are weighted by three-mer motif per library. (D) Meta editing analysis for all codons (black/yellow dots) in the indicated conditions, with y=x as a dashed line.

3AT treatment enriched footprints near His codons in coding sequences (Figure 3B). The protection window was strongest for the 50 nts centered at His codons, aligned with global ribosome footprint sizes (Figure 2B). Protection was asymmetric about His codons: edit activity returned to baseline by 25 nts downstream of the His codon, but editing was reduced for more than 25 nts upstream. This asymmetry is expected given the 5’–to–3’ movement of ribosomes, and the potential for subsequent ribosomes to pile up behind (5’) the His-stalled ribosome and protect additional upstream nucleotides. This protection pattern was specific to His codons (Figure S10). When we separated the two His codons, we observed stronger protection of CAU relative to CAC (Figure 3C), corroborating the relative stall strengths of CAU/CAC seen in 3AT Ribo-seq Data (*30*).

These data demonstrate that base editor accessibility recovers position-specific information on ribosome locations on mRNAs in a sample.

### Translational states can be deconvolved from single RNA molecule protection patterns

Detection of ribosome locations within polysomes on single mRNA molecules was previously elusive. For a given gene, one mRNA molecule could be densely packed with ribosomes, or many of its mRNA molecules sparsely occupied. Both scenarios appear identical in end-point assays of protein output and ribosome footprints from fragmented mRNAs. We reasoned that our enzymatic footprinting approach could address this deficiency and reveal snapshots of mRNAs in various ribosome-bound states.

First, we analyzed protection patterns on individual genes. To do so, we converted each molecule’s sequence of edits to a protection pattern by calculating the fraction of adenosines edited in a rolling 50 nt window along the molecule. We defined a gene’s protection pattern by averaging mRNAs’ protection patterns across the gene. Genes’ protection patterns resembled the metagene average (Figure 2C), but with reproducible gene-specific differences most apparent in the coding sequence. An example gene, *SSS1*, is shown (Figure 4A). *SSS1* exhibited reproducible dips in editing along its coding sequence, and protection of its sole His codon increased upon 3AT addition (Figure 4A, top).

**Figure 4:**
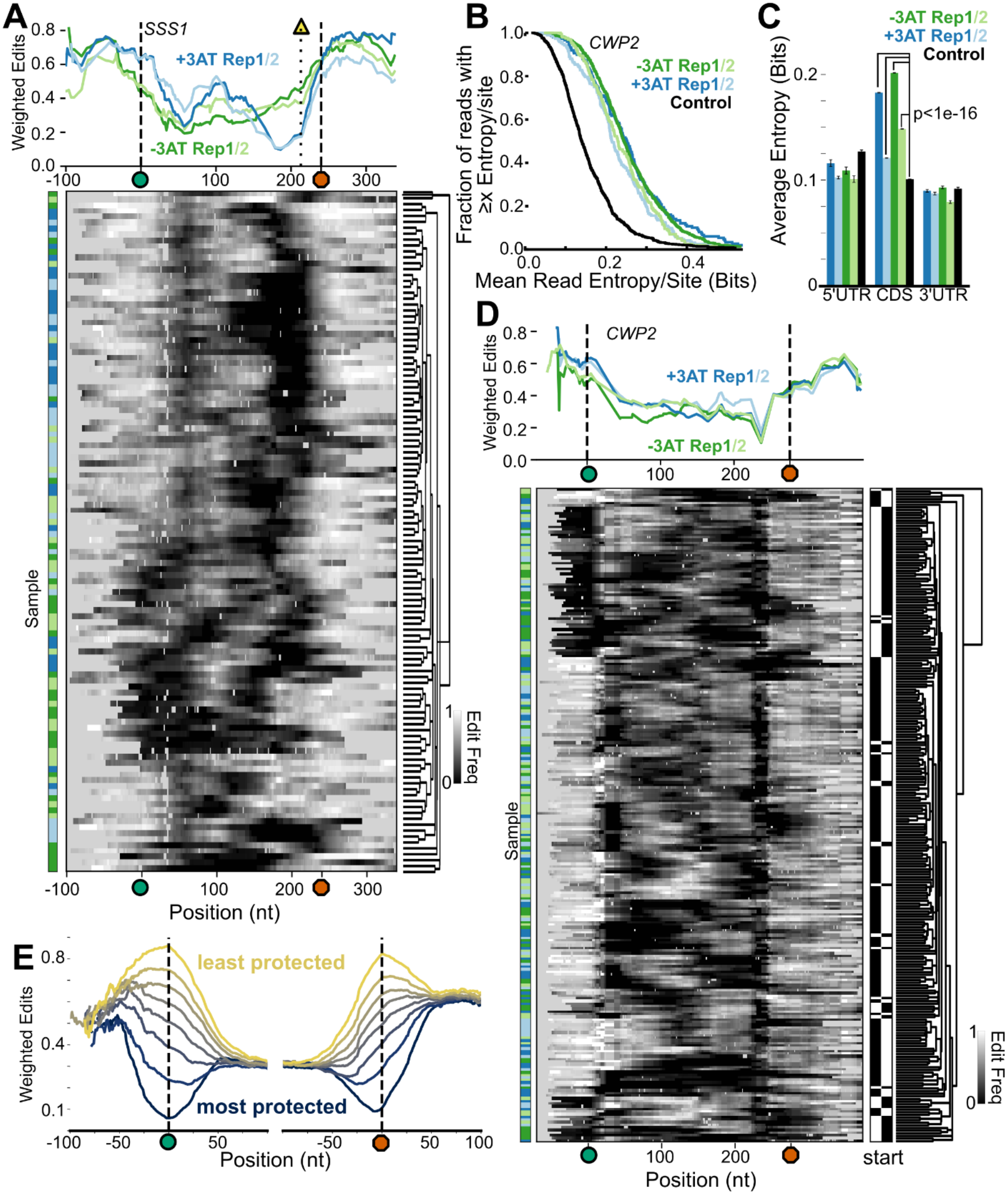
Capture of different translation states on single mRNAs. (A) Example of edit pattern (top) in the indicated samples for *SSS1*. Top plot shows the edit frequency averaged across reads in the indicated samples. Bottom plot shows the edit pattern for single reads in a 50nt rolling window, with more edits in white and less edits in black. Reads are clustered according to Jensen-Shannon Distance, with the dendrogram shown at right. Sample identity of reads is shown at left. The yellow triangle indicates the position of the sole His codon in the *SSS1* coding sequence. (B) Reads from translated samples are more heterogeneous than expected, exemplified by *CWP2*. For every sample, the average edit pattern was calculated by averaging across all reads. Then the Bernoulli-Kullback-Leibler divergence of every read relative to its sample-specific average was calculated (x-axis). (C) Average entropy across the indicated genic regions. Bars represent mean +/-SEM. Comparison between the indicated samples and Control was performed via Student’s T-test. (D) Same as (A) but for *CWP2*, which lacks His codons. The penultimate column indicates the start codon status (“start”), with edit frequency >0.5 indicating relative deprotection (first column, black), and edit frequency≤0.5 indicating relative protection (second column, black). (E) Reads across all libraries binned into octiles according to protection status of start and stop codons. Note asymmetrical protection pattern in intermediate octiles.

We next analyzed the individual molecules that contribute to a gene’s protection pattern and observed substantial heterogeneity (Figure 4A, bottom). Briefly, we used Jensen-Shannon Distances to measure the similarity between two molecules’ protection patterns and clustered the RNAs accordingly: two molecules with protection at similar positions will cluster together, and two molecules with protection at different positions will cluster further apart. We clustered *SSS1* mRNA molecules across all libraries, and observed that molecules from +3AT conditions clustered together, as expected since most RNAs have ribosomes at the His codon and thus yield similar protection patterns. RNA molecules from the -3AT condition exhibited much more diverse protection patterns, with some RNAs exhibiting protection patterns similar to +3AT, and other molecules exhibiting protection at distinct locations. Such variety is expected in -3AT as ribosomes would be dispersed throughout the coding sequence, and thus protect different regions on different mRNAs.

To better understand heterogeneity across RNAs, we quantified information content across single molecules. Briefly, we used Kullback-Leibler Divergence to assess the extent to which an RNA molecule deviates from its gene-specific average (*31*). Some deviation is driven by technical variability, such as sequencing errors and stochastic molecule–to–molecule variations in TadA editing *in vitro*. However, we observed consistently more heterogeneity in polysomal RNAs relative to heterogeneity in our control, ribosome-less sample (Figure 4B, S11). As would be expected from ribosome protection, heterogeneity was highest in the coding sequence (Student’s T-Test P-value < 10^-16^, Figure 4C). Taken together, these analyses are consistent with ribosome-driven protection differences among otherwise identical mRNA molecules.

Some genes lack His codons, and yet there were still clearly visible subpopulations of protection patterns. An example is shown, *CWP2* (Figure 4D). Distinct protection patterns are readily visible over the start codon, in which mRNAs exist in a deprotected or protected state, with similar patterns at the stop codon. Sorting mRNAs across all genes by start codon protection revealed progressive 5’–to–3’ shifts expected from elongation of ribosomes into the coding sequence, with a similar phenomenon at stop codons (Figure 4E). These analyses reveal the variation of ribosome locations expected for polysome-bound mRNAs.

### Single Molecule Footprinting of multiple ribosomes on single mRNAs

Given the hallmarks of translation detected in bulk (Figure 3) and on single transcripts (Figure 4) by our base editor strategy, we reasoned that PERCH (Figure 1) also would uncover ribosome locations on single molecules.

To understand the performance of PERCH on yeast RNAs at our observed edit efficiencies (38%, Figure S5), we benchmarked PERCH on synthetic data (Figure S12). We constructed synthetic data by taking sequenced, ribosome-less, TadA-treated yeast RNAs, and, *in silico*, replacing footprint-sized regions from a TadA-untreated sample. Receiver Operating Characteristic (ROC) curves showed an AUC of 0.94 for PERCH (Figure S12B). Errors occurred due to edit efficiency, footprint size, adenosine density, and editing differential between protected and unprotected states (Figure S12C-G), suggesting clear avenues for future optimization. We note that the model will exhibit poor behavior on certain translational complexes such as collided ribosomes due to the lack of clear de-protection between ribosomes, and the protection of an unusually large footprint size. Nevertheless, PERCH recovered many ribosome locations on the synthetic data accurately, and thus we applied it to our samples.

PERCH recovered footprints with clear signatures of translation (Figure 5A-D).

**Figure 5:**
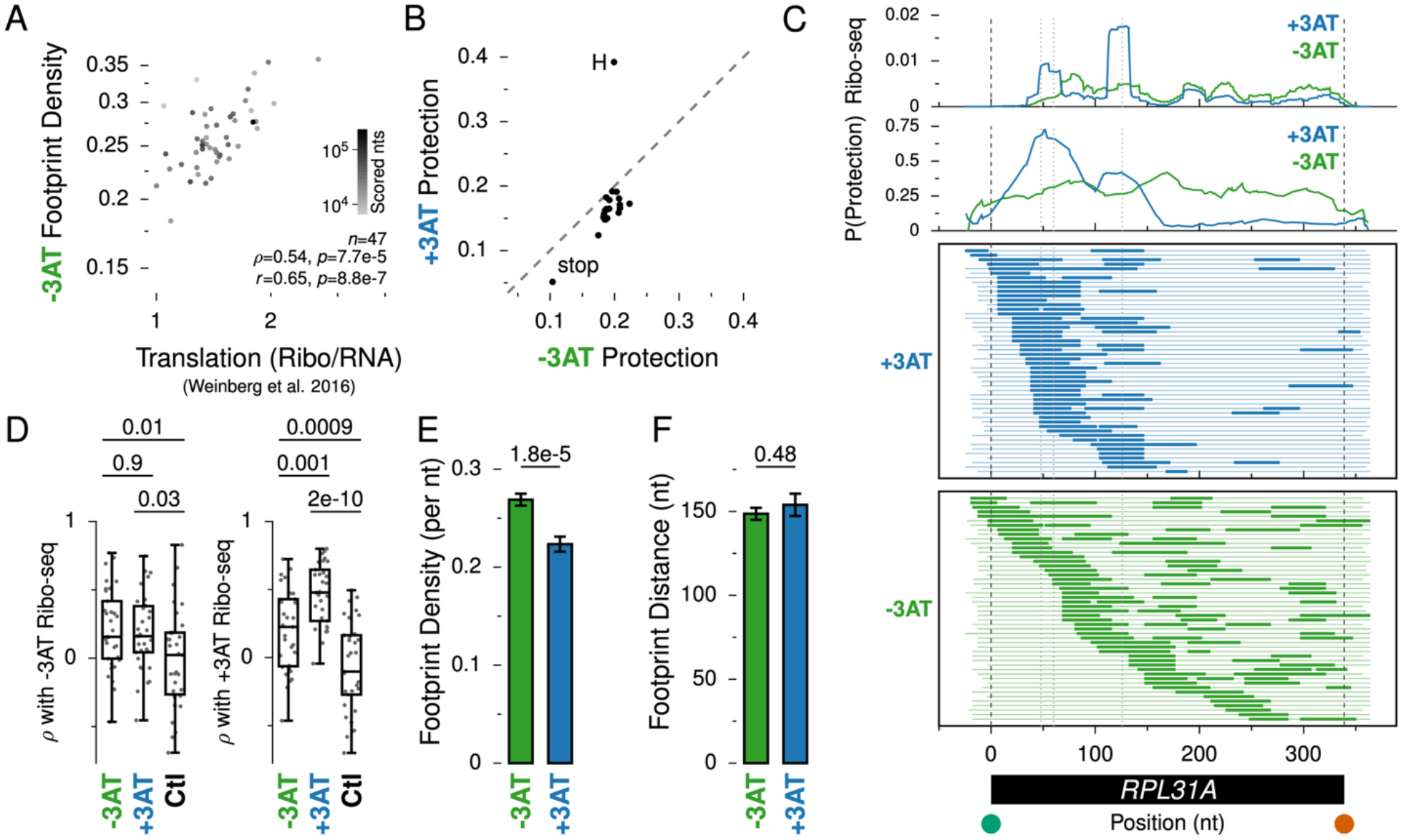
Statistical modeling of Polysome Footprinting data generates single molecule predictions of ribosome locations. (A) Comparison of protection calls per gene against that gene’s measure of translation via Ribo-seq from a prior study (*28*). Each dot is a gene, with scored nts indicating the number of nucleotides that were scored by HSMM, summed across all reads for that gene. (B) Overlap of protection calls with all codons in the libraries indicated, averaged across replicates. Axes are the fraction of each codon that is protected. (C) Comparison of Ribo-seq (*30*) (top graph) and Protection probabilities (this study, middle graph), along with individual reads shown below at the locus *RPL31A*. Ribo-seq and Protection graphs were obtained by averaging read counts (Ribo-seq) or protection probabilities (this study) (Methods). Start and stop codons indicated with dashed lines, and His codons indicated with dotted lines. (D) Spearman’s correlation between Ribo-seq read distribution and Protection calls across genes. Each dot is a gene, and its distribution of Ribo-seq reads was correlated with the distribution of Protection calls. Box-and-whisker shows the median and IQR of all such comparisons. Left plot is with -3AT Ribo-seq, right plot with +3AT Ribo-seq; both datasets from prior work (*30*). P-values for the indicated comparisons derived from ANOVA with Tukey’s post-hoc test. (E) Density of footprints in the indicated libraries, normalized such that every gene receives equal weighting. Bars shown mean+/-SEM. P-value from Student’s T-test. (F) Distribution of distances between footprints in the libraries shown, such that every gene received equal weighting, as mean+/-SEM. P-value from Student’s T-test.

Footprints-per-gene were well-correlated with Ribo-seq data (Figure 5A). Footprints were enriched in coding sequences in polysomal samples (Figure S13), and at His codons upon 3AT treatment (Figure 5B). As expected, the positional information of footprints across the coding sequence was similar to Ribo-seq, as shown for an example gene (*RPL31A*, Figure 5C) and in general (Figure 5D). Thus, predicted footprints exhibited clear characteristics of ribosome locations.

Prediction of ribosome locations on single molecules opens up the possibility of measuring translational parameters beyond single ribosome locations. For example, sucrose gradients showed lower levels of polysomes in +3AT relative to -3AT (Figure 2A, 3A), consistent with lower levels of translation reported previously (*32*). Consistent with lower translation, PERCH recovered a lower density of footprints in +3AT relative to -3AT, globally and gene-specifically (Figure 5E, S14A). As a second example, we analyzed the distances between footprints to estimate the distance between ribosomes in a polysome (Figure 5F, S14B).

Polysomal samples exhibited an average footprint distance of 149 nts (-3AT 148 nt, +3AT 150 nt). We varied model parameters and obtained a range of footprint spacing values from 131– 158 nts, indicating robustness to model assumptions (Methods, Figure S15). The 149 nt inter-footprint distance is similar to the prior estimate of yeast ribosome spacing, 156 nts (*33*).

These analyses demonstrate recovery of ribosome footprints on single mRNA molecules and illustrate applications of SMF to the study of mRNA translation on polysomes.

## DISCUSSION

Here we show that base editor treatment of mRNA complexes *in vitro* encodes mRNA accessibility in RNA modifications, which we subsequently detect via long-read sequencing. We demonstrate the utility of the approach to recover information on sites of DNA-RNA complexes (Figure 1), and of *in vivo*-generated ribosome-mRNA complexes (Figures 2-5). These experiments demonstrate SMF of mRNAs.

We derive translational parameters such as ribosome footprint size, translated regions, and ribosomes per unit mRNA (Figure 2). The ability to study these facets of translation with long reads will simplify the study of mRNA isoforms such as alternative 5’ and 3’UTRs that do not generate distinct ribosome footprints. We also demonstrate recovery of mRNA translational snapshots (Figure 4) and ribosome density (Figure 5E, F), aspects of translation that were challenging to interrogate with prior bulk, ensemble approaches. An exciting avenue for future work will be the genomic-scale study of mRNA translational heterogeneity (*34*). Careful qualitative analysis of single molecule fluorescence microscopy data has yielded measurements on translational heterogeneity for individual reporter genes in cells, but such measurements on a genome-wide scale were previously intractable. This and other future work will be enabled via application of the approaches outlined here.

High base editor activity is essential to the accuracy and precision of footprint mapping, and is an important parameter for optimization. In theory, one could expand our approach to other modifying reagents, such as dimethyl sulfate (A, C), 2’OH-modifiers (any nucleobase), or other RNA editing enzymes, provided that the reagent sufficiently distinguishes between free and bound RNA regions. Among these, a TadA that edits A and C nucleotides in DNA, TadDE (*35*), exhibited low activity against RNA in our hands. Other RNA editing enzymes will expand the number of editable sites, and could also couple footprinting with other BE-mediated approaches such as STAMP, TRIBE, and others (*19*, *21*, *22*).

Our proof-of-concept for footprinting focused on DNA oligos and ribosomes, though the approach can be extended to other RNA interactors such as RNA Binding Proteins and micro-RNAs (miRNAs). We demonstrate enzymatic footprinting can recover positions of multiple oligos or ribosomes on single mRNAs (Figure 1G, 5F). In theory this could also be extended to combinations of posttranscriptional regulators, *e.g.*, to determine the position of ribosomes on miRNA-bound and un-bound mRNAs. We expect that these applications will enable a quantitative and single-molecule informed understanding of posttranscriptional regulation, paralleling similar work with SMF and DNA regulation (*17*, *18*).

## METHODS

### Nanoluciferase Plasmid Construction

Nanoluciferase coding sequence was codon-optimized to maximize adenosine content and ordered as an IDT gBlock (JA-LT-45, Table S1) prior to cloning into pUC19, creating plasmid pJA1019 (Table S1).

### *In Vitro* Transcription

Nanoluciferase RNA was transcribed from pJA1019 with MEGAscript^TM^ T7 Kit from ThermoFisher (CAT# AM1333). *In vitro* transcribed (IVT) RNA was treated with DNase I and purified by phenol chloroform extraction (pH 7.4) and ammonium acetate precipitation.

### Oligo Footprinting

IVT nanoluciferase RNA (1 ug) was heat denatured at 99°C for 2 minutes with or without 100-fold molar excess ssDNA oligos (3.46 uL of 100 uM oligo #1 JA-AA-807 and/or oligo #2 JA-AA-808) in 15 uL milli-Q water via incubation at 94°C for 2 minutes before ramping down by -0.1°C/s to 25°C. Annealed ssDNA/RNA complexes were incubated with 8.3 uM purified TadA8.20 in 50 uL 30 mM HEPES-KCl, 10 mM Mg(OAc)_2_, and 50 mM KAc for 3 hours at 48°C. Reactions were quenched with quenching buffer (50 mM Tris–Cl, pH 7.0, 400 mM NaCl, 25 mM EDTA, 0.1% SDS), incubated with 0.12 units of thermolabile proteinase K (New England Biolabs, NEB P8111S) for 15 min at 37°C, and then at 55°C for 10’ to kill the reaction. TadA-treated RNAs were purified via ammonia acetate precipitation before nanopore cDNA sequencing with barcoded reverse transcription primers (JA-LT-53, JA-LT-54, JA-LT-55, JA-LT-56).

### TadA Purification

TadA8.20 used in oligo footprinting experiments was purified in-house using a published protocol as a guide (*24*). Briefly, Constructs were expressed in *E. coli* Rosetta 2 cells (3 L), induced at OD₆₀₀ ≈ 0.5 with 0.5 mM IPTG for 2 h at 30°C, then overnight at 16°C. Harvested cells were resuspended in lysis buffer (20 mM Tris-HCl pH 8.0, 300 mM NaCl, 10% glycerol, 30 mM imidazole, 5 mM BME, protease inhibitors), sonicated, and clarified at 15,000 rpm for 45 min. Lysate was applied to Ni-NTA resin, washed sequentially with lysis buffer, high-salt buffer (800 mM NaCl), lysis buffer, and eluted with 300 mM imidazole. Eluate was dialyzed overnight at 4°C against 20 mM Tris-HCl pH 7.5, 250 mM NaCl, 10% glycerol, 5 mM BME with TEV protease, then passed over Ni-NTA resin in 30 mM imidazole to remove the cleaved tag and protease. Cleaved proteins were diluted to 62.5 mM NaCl and purified over heparin columns with a 100 mM–1 M NaCl gradient. Peak fractions were concentrated (10 kDa MWCO), flash-frozen, and stored at −80°C.

TadA8r used for polysome footprinting was obtained from the QB3 MacroLab at the University of California, Berkeley using a published protocol as a guide (*36*). Briefly, TadA8r was purified similar to TadA8.20 with an additional size-exclusion chromatography step as the last step of purification.

### Deamination Assay

TadA (5 µM) was incubated with 5 nM Cy5-labeled substrate oligonucleotide JA-AA-900 in TadA incubation buffer (30mM HEPES-KCl pH 7.5, 10mM Mg(OAc)_2_, 50mM KAc) at 37°C or 48°C. Aliquots were removed at 0, 5, and 60 min and quenched on ice. Samples were treated with thermolabile proteinase K, recovered by ammonium acetate/ethanol precipitation, and resuspended in nuclease-free water. Deaminated product was detected by Endonuclease V cleavage (37°C, 60 min) and resolved on a 15% polyacrylamide gel. Gels were imaged on a LI-COR imager (700 nm channel) and cleavage products quantified in Empiria Studio.

### *S. cerevisiae* Growth Conditions

We obtained *HIS3^+^* cells (YJA095, *ade2-1 can1-100 HIS3 leu2-3,112 trp1-1 ura3-1 GAL*), a strain previously known as SCY18 and JRY3009. Yeast were grown in synthetic defined liquid media lacking histidine at 30°C until OD₆₀₀ ≈ 0.5. Cultures were then treated with 100mM 3-AT for 1 hour in parallel with no drug cultures. Cells were harvested via fast filtration and flash frozen in liquid nitrogen.

### Preparation of Polysome Footprinting Lysates

Cells were ground with a Retsch cryomill and stored at -80°C until ready for use. Cell pellets were resuspended by vortexing in lysis buffer (100mM HEPES-KOH pH7.5, 50mM KCl, 10mM Mg(OAc)_2_, 1% TritonX, 1mM DTT, 0.1mg/mL CHX, 0.1mg/mL ANS). Samples were centrifuged at 10,000 rcf at 4°C for 10 minutes and the supernatant was moved to a pre-chilled tube. 10-60% sucrose gradients were made by pouring each sucrose layer sequentially and freezing in between in 1X Sucrose Gradient Buffer (SGB, 10-60% sucrose, 15mM Tris pH7.4, 300mM NaCl, 15mM MgCl_2_, 0.1 mg/mL CHX, 0.1 mg/mL ANS). Samples were applied to the top of a sucrose gradient and ultracentrifuged in a SW41 rotor at 40,000 RPM at 4°C for 2 hours.

After ultracentrifugation, gradients were run on a fractionator (Teledyne Isco) and monosomes and polysomes were collected.

RNA affinity purification by poly-lysine (RAAPL) (*37*), a poly-lysine bead-based approach to purify polysomes, was performed to concentrate fractions to 50 uL, and Cytiva G-50 columns were used to buffer swap fractions into TadA incubation buffer (30mM HEPES-KCl pH 7.5, 10mM Mg(OAc)_2_, 50mM KAc, 0.1mg/mL CHX, 0.1mg/mL ANS). Replicate 1 samples were incubated with 9 uM Tad8r and 100 units of SUPERase·In™ RNase Inhibitor (Thermofisher AM2694) for 1 hour at 37°C. Replicate 2 samples were incubated in 13.5 uM Tad8r and 150 units of SUPERase·In™ RNase Inhibitor. Samples were purified via phenol chloroform extraction (pH 7.4) and ammonium acetate precipitation. In order to circumvent issues with oligo-dT capture stemming from edited polyA tails, we polyA-tailed RNAs *in vitro* with ONT’s protocol using NEB *E. coli* polyA polymerase (NEB M0276S) prior to ONT direct-cDNA sequencing.

### ONT direct-cDNA Sequencing

We carried out direct-cDNA sequencing via a modified SQK-LSK114 protocol to reduce enzymatic steps and potential biases stemming from TadA-edited RNAs. TadA converts adenosines to inosines, which are read as guanosines during first strand synthesis, resulting in aberrantly high GC-content which can confound standard library preparation protocols. Briefly, following first strand synthesis with Induro (NEB, Cat: M0681S) with a 5’ phosphorylated reverse transcription primer (JA-LT-53, JA-LT-55, JA-LT-57, JA-LT-59, JA-LT-65), we annealed a complementary oligo (JA-LT-54, JA-LT-56, JA-LT-58, JA-LT-60, JA-LT-66, respectively) with the 3’A overhang required for adapter ligation. Adapter ligation and onwards proceeded via the standard SQK-LSK114 protocol for Flongle or MinION sequencing. Raw POD5s were basecalled with Dorado model dna_r10.4.1_e8.2_400bps_sup@v5.2.0. Oligo footprinting libraries were basecalled with ONT Guppy model dna_r10.4.1_e8.2_260bps_sup-v4.1.0. All libraries were sequenced in this manner with the exception of the untreated, oligo-less control library which was sequenced via a PCR-based version of this protocol.

### Data Processing

Due to the edited nature of TadA-modifed RNAs, they will exhibit high A-to-G substitution rates and map poorly with conventional alignment strategies. To bypass this, we developed a two-pass alignment strategy. In the first-pass, we followed in the footsteps of the bisulfite sequencing field (*38*) and mapped reads in three nucleotide space with minimap2. Briefly, we recoded *in silico* every A to a G in both our reads and in our plus-strand reference, mapped with minimap2, and restricted to forward alignments. To obtain alignments to the minus-strand, we reverse complemented our reads and plus-strand reference and mutated T’s to C’s and restricted to forward alignments again. The first-pass alignment assigned reads to loci well, but visual inspection of alignments revealed poor local alignment. Therefore we added a second-pass alignment. We filtered for reads with mapQ scores > 1 and less than 50% soft-clipped nucleotides. The aligned part of each kept read was then realigned with local Smith–Waterman alignment (parasail) against the unmutated reference, spanning the minimap2 hit plus 50 nt on each side. The scoring matrix was asymmetric: reference A / read G (or T/C for minus-strand reads) received a positive–but reduced relative to identity–score as a candidate edit, while the reverse substitution–not expected as TadA cannot edit G-to-A–received a full mismatch score.

We merged alignments into a final bam file, and compared the original non-recoded read sequence to the non-recoded reference to infer TadA edits. To compactly store information about each read such as sequence, edit locations, transcript identifier, gene_biotype, etc., we generated an intermediate file type and stored it as a parquet file for downstream analyses.

These processing scripts can be found in our Github repository.

### Edit Frequency Calculation

We calculated the protection at a given position in an RNA by averaging edits at adenosines within a window centered at that position in a transcript (spliced) coordinate system. For oligo footprinting, we used a window size of 20nts, and for polysome footprinting, we used a window size of 50nts. To account for sequence-context bias in TadA editing (Figure S5A), the edit frequency was motif-weighted: each adenosine’s contribution to its windows’ averages was weighted by the inverse of its 3-mer context’s baseline editing rate, calculated per library. Thus, an edit at a rarely-edited motif contributes more than an edit at a commonly-edited motif. The Weighted Edit Frequency was used for all analyses, unless otherwise indicated (Figure S2, S5).

### Entropy and Hierarchical Clustering Analyses

The entropy of a read was calculated via its Bernoulli Kullback-Leibler Divergence relative to the sample-wide average of all reads mapping to that transcript identifier. For each sample, the average edit pattern for a given transcript identifier was calculated by averaging the edit frequency at each position across all reads spanning that position. This generated an observed average edit pattern, *Q* = (*q*_1_, *q*_2_, *q*_3_, … *q*_n_). For an edit pattern *P* = (*p*_1_, *p*_2_, *p*_3_, … *p*_n_) from a given read, its entropy was calculated at a position *i* via the Bernoulli Kullback-Leibler Divergence (*D_KL_*):

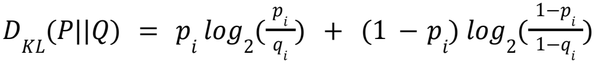

The overall entropy of a read was calculated by averaging *D_KL_* across all positions in the read.

To visualize single-molecule occupancy patterns, we clustered reads according to their edit patterns using Jensen-Shannon Distances, *JSD*. For two reads with edit patterns *P* and *Q*, their *JSD* was defined as:

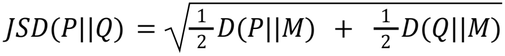

where *M* is the mixture distribution obtained by taking the point-wise average of all sites within *P* and *Q*. For polysome footprinting experiments, we used agglomerative clustering and recomputed distances after each merge: after computing the matrix of all *JSD*, the minimum distance was identified, the edit patterns *P* and *Q* combined into the mixture distribution *M*, and then distances recomputed and the process repeated. For oligo footprinting experiments, this clustering algorithm exhibited poor behavior due to the high edit efficiency. Thus, we clustered reads using Ward’s Method, which minimizes variance within clusters.

### Hidden Semi-Markov Model

To call footprints on single mRNA molecules, we implemented a custom Hidden Semi-Markov Model (HSMM, PERCH) (Github). The model uses two hidden states: protected (oligo- or ribosome-bound) and unprotected (oligo- or ribosome-free). Hidden states were inferred from the observed TadA editing frequency in each of two training libraries. Per-position editing frequencies were calculated from a TadA-modified, oligo-free (or ribosome-free) library, which captures the editing rate at accessible positions, and a TadA-untreated, oligo-free (or ribosome-free) library, which captures spurious edits due to sequencing and alignment artifacts. We applied a restriction for positions with at least 100 reads in each library, and Laplace smoothing was applied to stabilize edit estimates. For the ribosome-free library, we split the TadA-modified library in two *in silico*, and randomly assigned half the reads to a training set, and the other half to a test set.

Given the ∼50nt protection signature from ribosomes, and ∼30nt protection signature from oligos, we added a term for the duration of the protected state, creating an HSMM. The protected-state duration distribution was initialized from an empirical Gaussian fit to the inter-edit distance distribution, reflecting the observed ribosome (or oligo) footprint size (Table S2).

The state prior was set to reflect an expected ribosome spacing of ∼150 nt with a ∼50 nt footprint. For the ribosome-free control and oligo-free libraries, Gaussian fitting failed, as expected given the absence of a ribosome/oligo protection signal, and so the HSMM was run with the average parameters of the other libraries.

For oligo footprinting experiments, the Viterbi algorithm was applied to find the single most probable state sequence per molecule. We benchmarked performance of HSMM calls during oligo footprinting by obtaining a 95% Confidence Interval (CI) from 1,000 bootstraps of 100 reads per sample, sampled with replacement. For polysome footprinting experiments, the Viterbi algorithm produced a high false negative rate owing to considerably lower TadA activity (Figure S12C). To address this, we utilized the forward-backward algorithm and applied argmax decoding to assign state occupancy. Argmax decoding maximizes the accuracy of state calling for each position by marginalizing over all possible paths, and is more robust to sparse observations.

### Computing Inter-Edit Distance

To characterize the length of protected regions, we computed distances between edited nucleotides in TadA-modified reads. For a read spanning a coding sequence, for each unedited codon, we measured the length of the unedited run of nucleotides surrounding that codon as the distance to the nearest edited A on either side. That distance calculation was repeated for all unedited codons spanned by that read, and then repeated across all reads in a sample.

### HSMM Footprint Density and Inter-Footprint Spacing

After running the HSMM, a position was deemed protected, *i.e.*, in a footprint, if P(Protection)>0.5. For protection of amino acids (Figure 5B), for every read spanning an in-frame codon, that codon was defined as protected if the P(Protection)>0.5 for the 30 nucleotides centered on that codon, and was defined as not protected if the P(Protection)≤0.5 for the 30 nucleotides centered on that codon. Discordant areas of mixed P(Protection)>0.5 and P(Protection)≤0.5 were omitted.

For computation of inter-footprint spacing, we first defined an overall footprint density per gene. We then filtered out potential false positives by identifying the maximum footprint density per gene in the ribosome-less sample, and then filtering out all genes below this threshold in the polysomal samples. We subsequently restricted to reads containing >1 protected region, and calculated distances between footprint midpoints. To assess the contribution of state transition probability parameters to the inter-footprint distance calculation, we ran the HSMM using transition probabilities equivalent to 100, 150, and 200 nt ribosome spacing (Figure S15), which yielded observed ribosome spacings of 131, 149, and 158nts.

### Average Weighted Edit Profile, Meta-Coding Sequence, and Meta-Amino Acid analyses

To analyze the average mRNA weighted edit pattern across for a given transcript (Figure 4A,D top), we averaged edits across single reads. For every read, we calculated the weighted edit frequency at each position, indexed by that position’s distance to the start and stop codons. We then averaged across all reads mapping to a given transcript, yielding an average per-position edit frequency, with zero indicating protection in all reads, and one indicating accessibility in all reads.

We performed the meta-Coding Sequence analysis (Figure 2C) by averaging across all genes’ average per-position protection, with filters and corrections. To mitigate noise, we filtered for genes with at least 10 reads. We weighted every read by the associated transcript’s average edit frequency in the control, ribosome-less sample. This was done to correct for correlations between transcript length and edit frequency in UTRs that spuriously inflated edit frequencies in UTRs. Transcripts with an average edit frequency <0.2 in the control sample were excluded.

Every transcript’s average per-position protection pattern was then averaged, yielding a meta-Coding Sequence profile where every transcript received equal weight.

Editing frequencies relative to codons were computed similarly, with reads centered about the first nucleotide of each codon. We omitted the control weighting as the UTR inflation did not appreciably affect coding sequences.

### TadA Protection Correlation with Ribo-seq

To examine the relationship between translational and TadA edits per-gene, we computed per-read weighted editing frequencies across each gene’s 5′ UTR, coding sequence, and 3′ UTR. Regions with fewer than five adenosines (*e.g.*, short, A-poor UTRs) were excluded from further calculations. Per-gene average editing frequencies were computed across reads with at least 10 reads. Translation (Figure 2D) was computed as the ratio of Ribo-seq RPKM to non-poly(A)-selected RNA-seq RPKM (*28*).

### Ribo-Seq Data Processing

For +3AT Ribo-seq (Figure 5C,D), we reanalyzed published ribosome footprint data (*30*).

Briefly, read lengths were restricted to 21, 28, 29, and 30nts. We corrected for capture bias in read counts by calculating the over/underrepresentation of a given dinucleotide at the 5’end and 3’end of a read relative to internal positions, and then dividing the read count by that over/underrepresentation. Thus if a read had a rarely seen 3’dinucleotide, that read count was weighted more heavily. Ribosome footprint positions were calculated assuming a 12nt P-site offset, and the Ribo-seq data was smoothened with a 20nt rolling window average across the coding sequence. For positional correlation analysis (Figure 5D), the correlation between Ribo-seq and Footprinting was calculated using Spearman.

## ACKNOWLEDGEMENTS

We thank Weixin Tang for sharing a batch of TadA8.20 enzyme. We thank Rohinton Kamakaka for the YJA095 yeast strain. We thank members of the Arribere Lab for critical feedback. This work was supported with an R21 awarded to J.A.A. (R21GM148845), and an R35 awarded to C.P.L. (R35GM160398).

## DATA AVAILABILITY

Code will be available on Github, and raw and processed files via NCBI SRA.

