## Supplementary Figures and Tables for "Enzymatic footprinting of single RNA molecules"

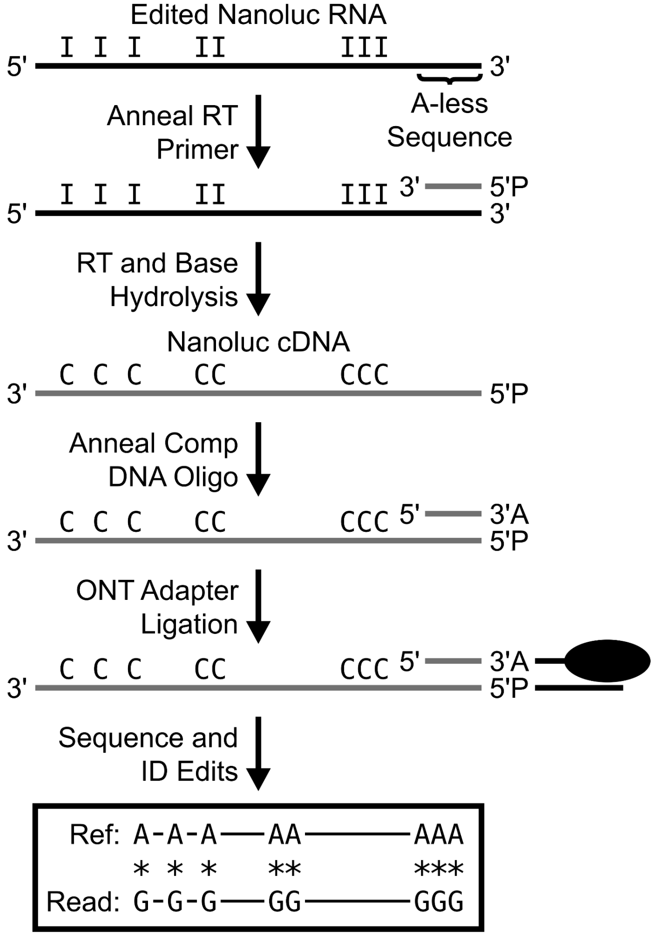

**Figure S1: Strategy to capture modified nanoluc and to identify edited sites.**
Nanoluciferase RNA was designed to include an A-less sequence at its 3’ end for facile capture and sequencing. Reverse transcription was performed with a primer with a 5’ phosphate complementary to the A-less stretch and a complementary DNA oligo with a 3’A was annealed prior to adapter ligation according to ONT SQK-LSK114 cDNA sequencing protocol. TadA edits were identified after alignment by searching for A-to-G mismatches between the reference and RNA sequences.

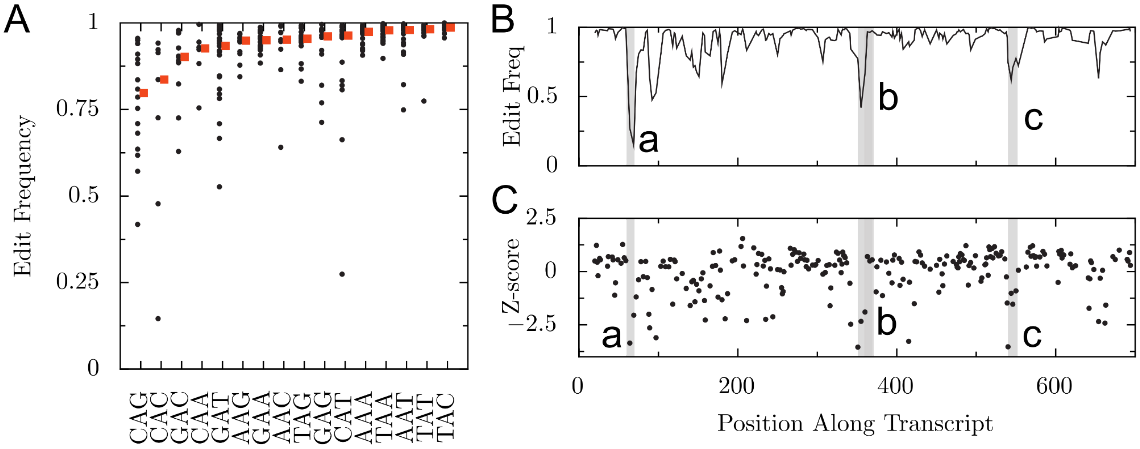

**Figure S2: Oligo-independent nanoluciferase edits coincide with inverted repeats and poorly edited motifs**
(A) Distribution of observed edit frequencies for the indicated three-mers. Every dot is a different location of that three-mer within the nanoluciferase construct, and the median is indicated in a red box. (B) Edit frequency per reference position, without window smoothing. Gray shading marks candidate short stem-loops found in the reference sequence. A candidate short stem loop was defined as a 5-nt sequence whose perfect reverse complement occurs 0–4 nt downstream. Three regions of candidate stem loops are indicated (a), (b), and (c). (C) Bottom panel shows the edit frequency z-score normalized using the mean and standard deviation for all instances of a three-mer from (A). Each dot is an adenosine.

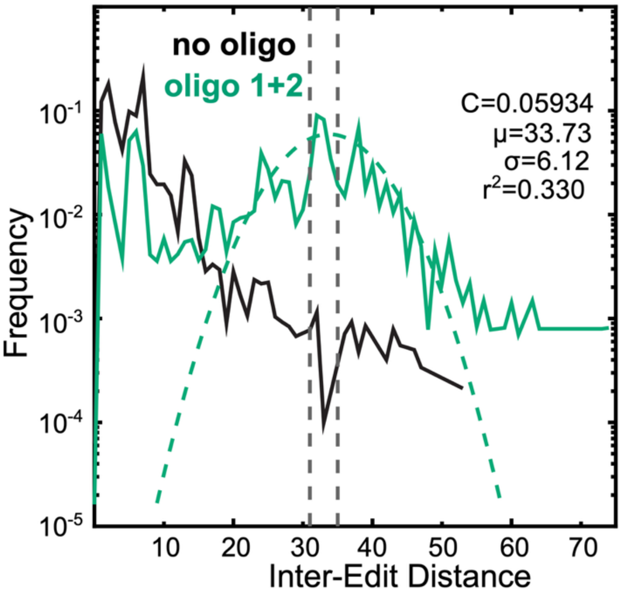

**Figure S3: Fitting of footprint length parameter for oligo footprinting experiments**
Distribution of the frequency of distances between TadA edits centered on each codon. A Gaussian function was fitted to the oligo1+2 curve to generate a probability mass function to serve as an estimate of footprint length during HSMM training.

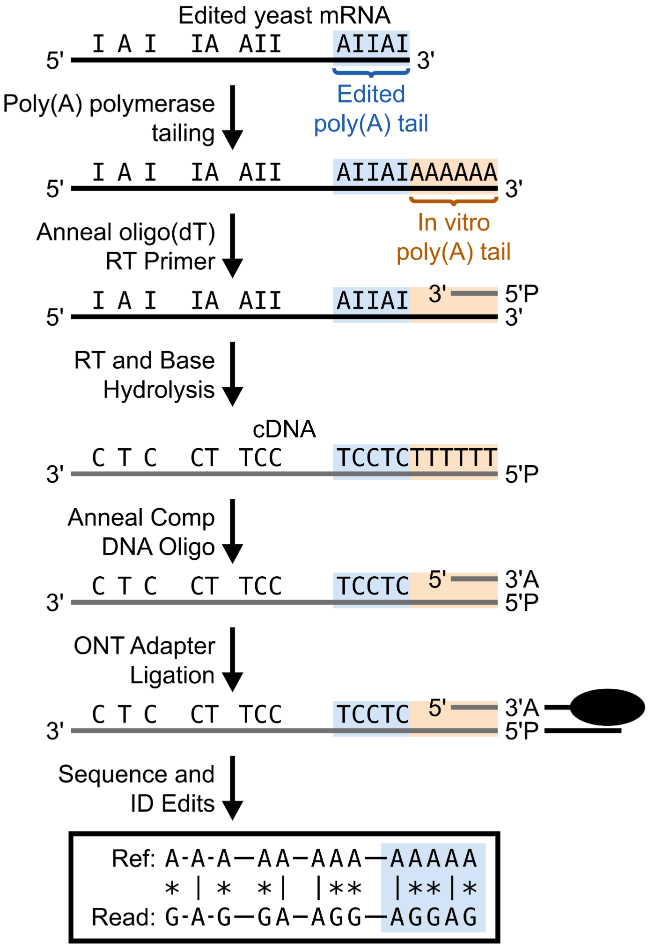

**Figure S4: Pipeline for capture and sequencing TadA-treated yeast RNA**
Yeast mRNAs were incubated with TadA, complicating capture with oligodT-based reverse transcription. To bypass this, we added untemplated adenosines *in vitro* with *E. coli* polyA polymerase prior to ONT direct-cDNA sequencing.

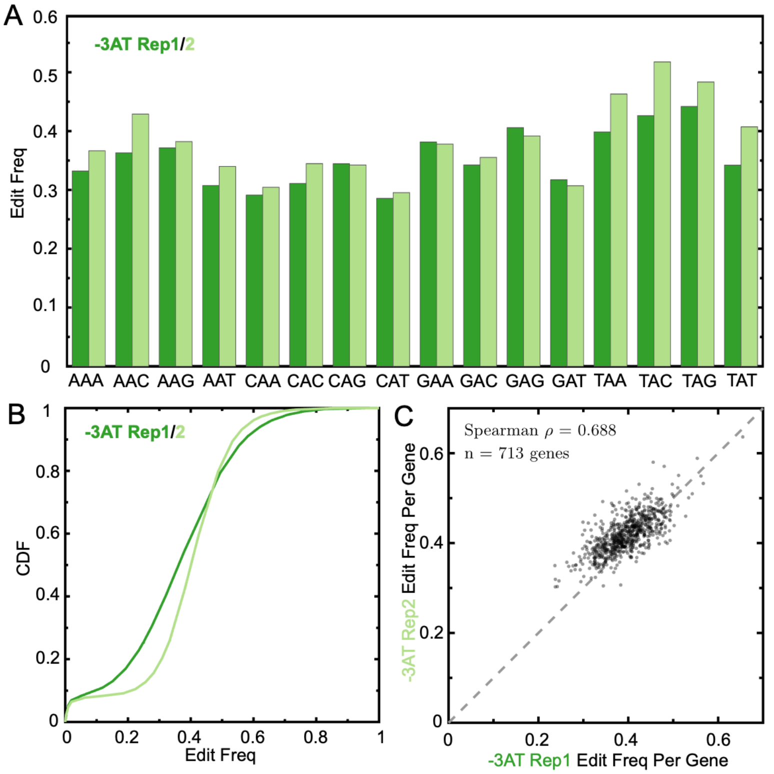

**Figure S5: Edit efficiency in polysome footprinting**
(A) Mean TadA editing preferences for every editable three-mer context was computed across polysome footprinting libraries. (B) Cumulative distribution function of TadA editing per molecule. (C) Average editing per gene (dots) was computed and Spearman correlation was calculated between replicates to assess reproducibility of gene-specific TadA edits.

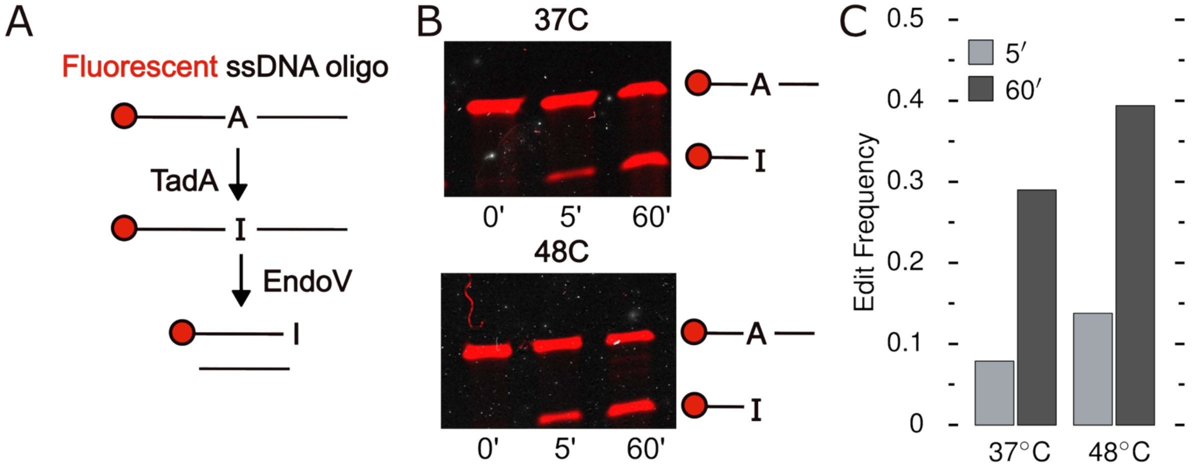

**Figure S6: Effect of temperature on TadA edit efficiency**
(A) Schematic of oligonucleotide editing assay. Fluorescent oligos with a single editable adenosine were incubated with TadA and the lone adenosine is converted to inosine. Oligos

were then incubated with Endonuclease V which cleaves at inosines. Reaction products were visualized on a 15% TBE-UREA gel (B) and editing assessed as the ratio of cleaved products relative to the total lane signal (C).

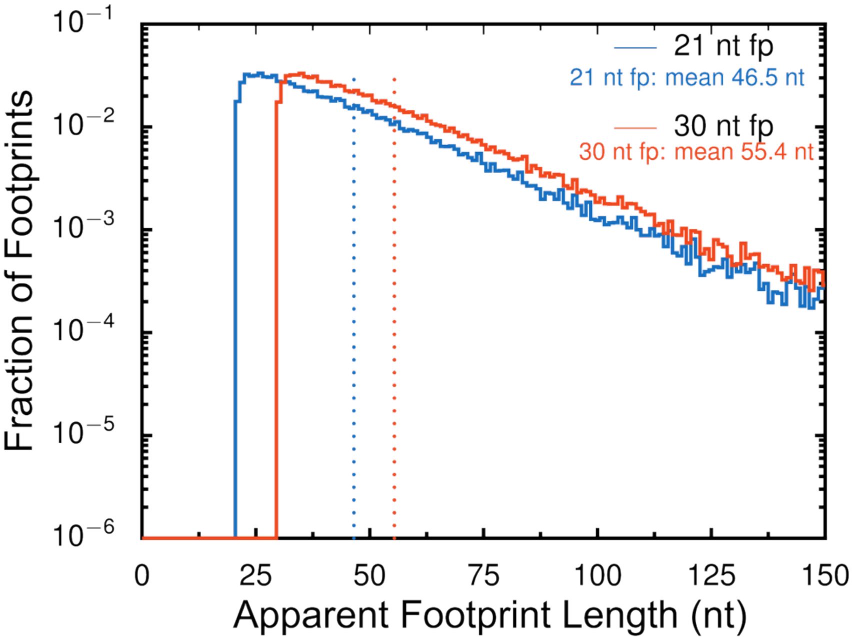

**Figure S7: Footprint size expectations from simulations**
Footprints lengths protected by anisomycin (21nts, blue) or cycloheximide (30nts red) were randomly placed within reads from the control ribosome-less library. The distance from the first edited adenosine upstream of the footprint 5'bound to the first edited adenosine downstream of the footprint 3'bound was recorded as the apparent footprint length. The distribution of apparent footprint lengths across all footprints is shown (solid line), as well as the mean (dotted line).

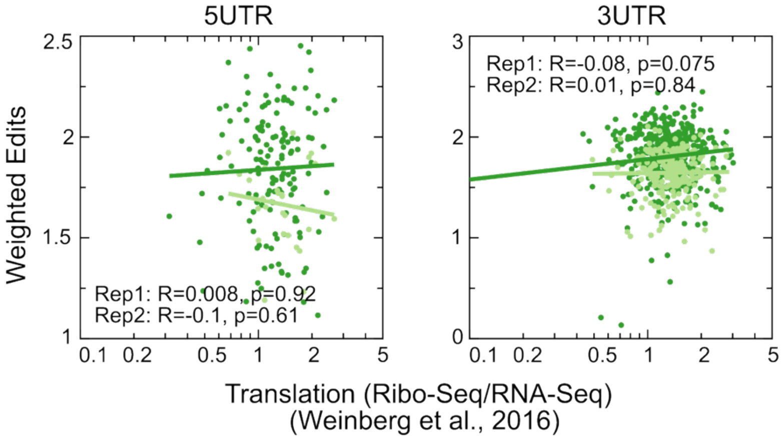

**Figure S8: Lack of correlation between Ribo-seq and UTR protection**
Relationship between editing and translation. An overall score of TadA editing across a gene’s untranslated regions (UTR) was defined (y-axis, this study), and compared to the same gene’s measure of translation via ribosome footprint profiling from a prior study (*28*). Spearman correlation analysis for the replicates is indicated.

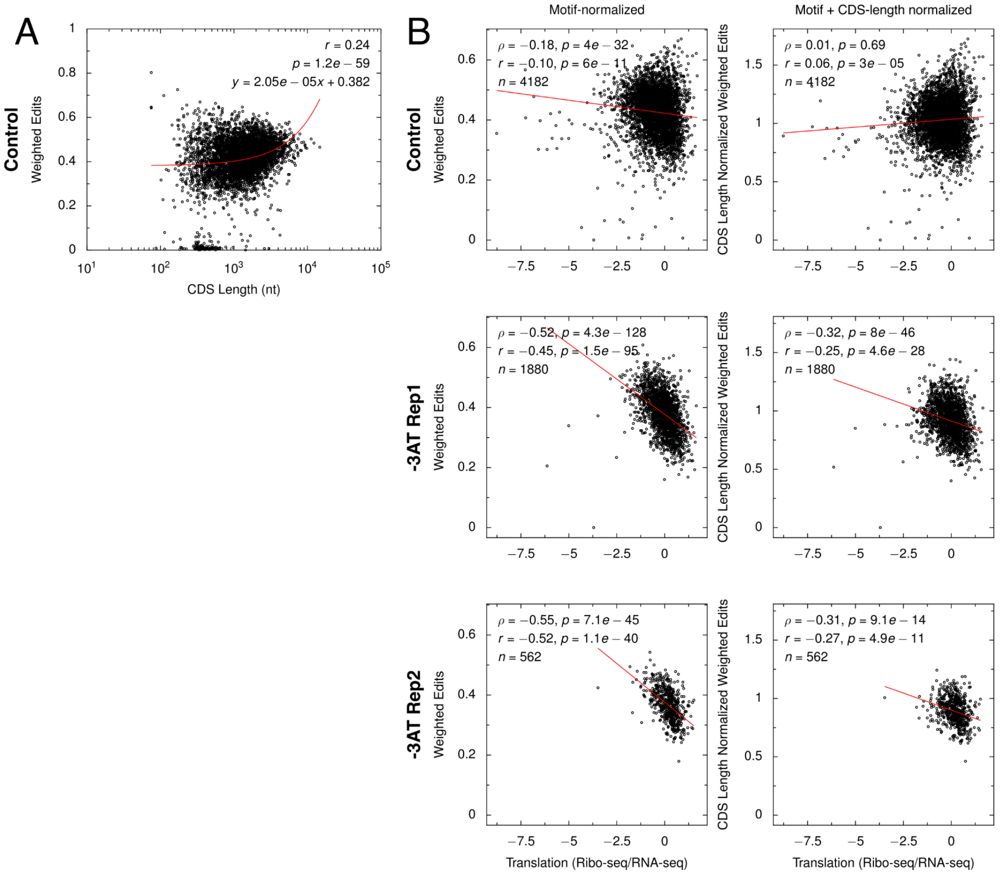

**Figure S9: Coding sequence length correction reduces correlation between Ribo-seq/RNA-seq and protection**

(A) Relationship between coding sequence length and protection in a ribosome-less sample (Control). Y-axis is three-mer-normalized edit frequency per gene (dots). Least squares regression was performed to obtain a line-of-best-fit (red), which was used to derive a correction factor for every gene. (B) The first column shows the three-mer-normalized edit frequency, and the second column shows the effect of adding the coding sequence length normalization from (A). Spearman’s $\rho$ and Pearson’s R are indicated, as well as the number of genes (n). Each row is a different library, labeled at left.

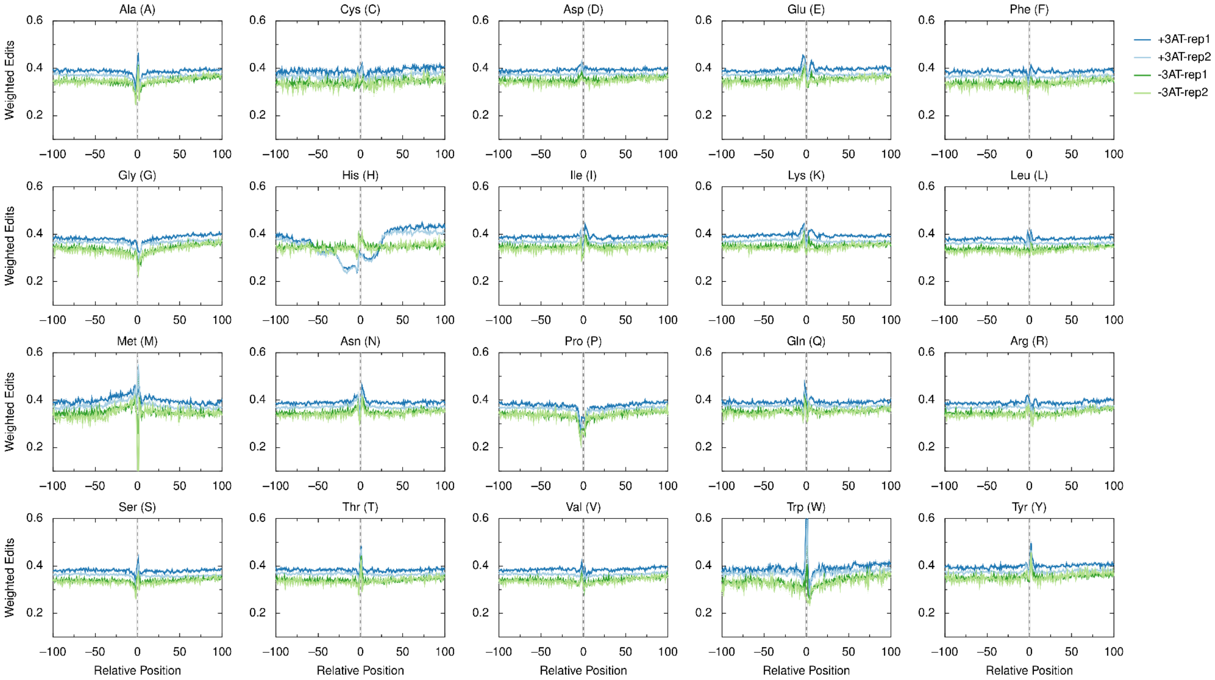

**Figure S10: Effect of 3AT on protection at all codons**

Meta-editing analyses for each amino acid across polysome footprinting libraries.

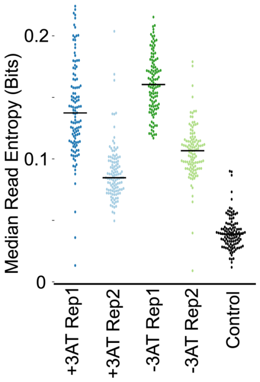

**Figure S11: RNAs exhibit greater heterogeneity in translated samples**

Each dot is a gene. Entropy was calculated as described in the main text.

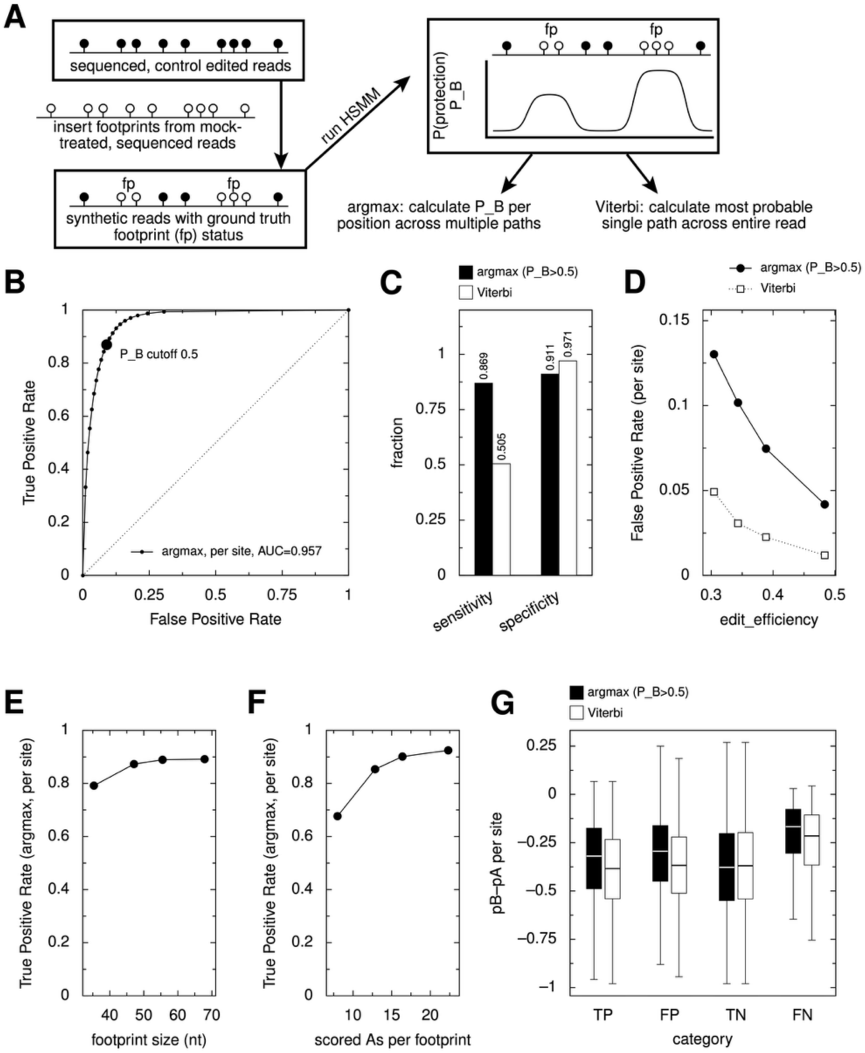

**Figure S12: Performance of PERCH on synthetic yeast data**
(A) Construction of synthetic data. Reads from TadA-treated ribosomeless control library were sampled, and footprint-sized regions were replaced with sequences from untreated ribosome-less control library, yielding a synthetic dataset. The synthetic dataset was run through the HSMM (PERCH), and probability of protection calculated (P_B). Two means of hidden state (protected/unprotected) inference were performed: argmax, which maximizes per-site accuracy, and Viterbi, which maximizes overall path probability. (B) ROC curve for argmax decoding at different P_B cutoffs. The P_B cutoff of 0.5 used elsewhere in the supplementary and main figure is indicated. (C) Sensitivity (TPR) and specificity (1-FPR) are indicated for the two inference methods. (D) Reads were binned into quartiles according to their edit efficiency (edited adenosines divided by all adenosines), and FPR calculated across the quartiles. (E) Similar to (D), footprints were binned according to their ground truth size, and TPR calculated

across the bins. (F) Similar to (E), footprints were binned according to the number of adenosines per footprint, and TPR calculated across the bins. (G) For each of the indicated categories, the HSMM model parameters pB (edit efficiency in unprotected samples) minus pA (edit efficiency in protected samples) is indicated. Categories are True Positives (TP), False Positives (FP), True Negatives (TN), and False Negatives (FN).

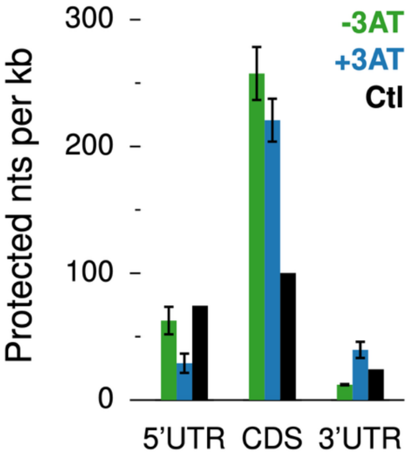

**Figure S13: Protected calls per gene region**
Distribution of protected calls across gene regions, as output from HSMM. Frequency of calls is normalized by gene region length and number of reads spanning the region.

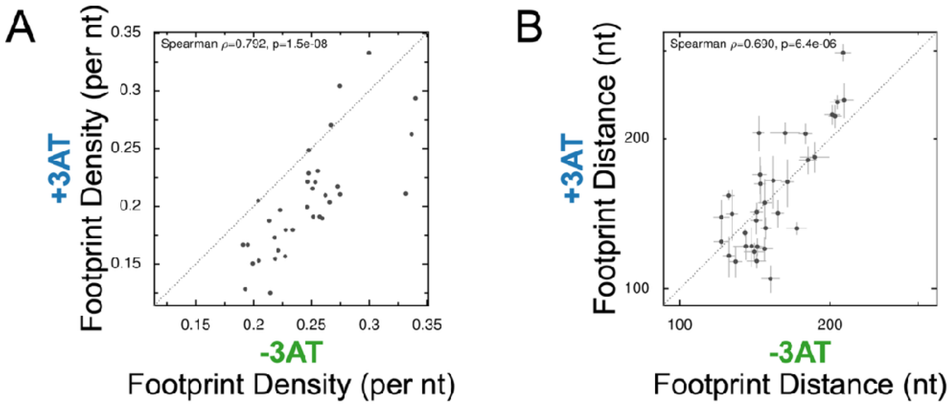

**Figure S14: Gene-specific footprint densities and distances**
(A) Comparison of footprint densities in +3AT and -3AT. Each dot is a gene, with its footprint density calculated across all reads. (B) Comparison of footprint distances in +3AT and -3AT. Each dot is a gene, with the mean+/-SEM of footprint distances shown for all reads with at least 2 footprints in the coding sequence.

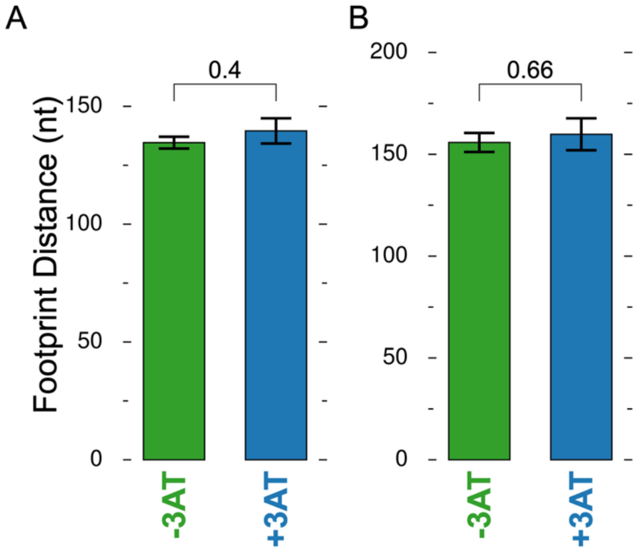

**Figure S15: Effect of transition probabilities on footprint distance inference**
(A) Inter-footprint distance using transition probability equivalent to 100nts inter-footprint spacing as a model prior. (B) Same, with 200nts.

### SUPPLEMENTARY TABLES

**Table S1:**

| Alphanumerical Identifier | Oligo Seq | Description |
| --- | --- | --- |
| JA-AA-900 | 5Cy55/<br>GTGGTTGGGTTTGGGTTTGTTTGaG<br>cTTGTGTTGTTGTTG | ssDNA oligo for in vitro assay of deamination by TAD, contains a 5’ fluorophore, one adenosine, and one cytosine. |
| JA-LT-53 | /5PHOS/GG ATGT<br>GCAACGAAGACAAACCGC | RT primer for nanoluc, barcode3 (bc3), for direct cDNA sequencing |
| JA-LT-54 | GCGGTTTGTCTTCGTTGC ACAT CC<br>A | complementary to JA-LT-53, adds 3'A overhang |
| JA-LT-55 | /5PHOS/GG CGTA<br>GCAACGAAGACAAACCGC | RT primer for nanoluc, bc4, for direct cDNA sequencing |
| JA-LT-56 | GCGGTTTGTCTTCGTTGC TACG CC<br>A | complementary to JA-LT-55, adds 3'A overhang |

| | | |
|---|---|---|
| JA-LT-57 | /5PHOS/GG GCCA<br>GCAACGAAGACAAACCGC | RT primer for nanoluc, bc5, for direct cDNA sequencing |
| JA-LT-58 | GCGGTTTGTCTTCGTTGC TGGC CC<br>A | complementary to JA-LT-57, adds 3'A overhang |
| JA-LT-59 | /5PHOS/GG TGGC<br>GCAACGAAGACAAACCGC | RT primer for nanoluc, bc6, for direct cDNA sequencing |
| JA-LT-60 | GCGGTTTGTCTTCGTTGC GCCA CC<br>A | complementary to JA-LT-59, adds 3'A overhang |
| JA-LT-65 | /5phos/<br>ACTTGCCTGTCGCTCTATCTTCTTTT<br>TTTTTTTTTTTTTTTTVN | Anchored primer from Ligation sequencing V14 - Direct cDNA sequencing (SQK-LSK114) |
| JA-LT-66 | GAAGATAGAGCGACAGGCAAGTA | complementary to JA-LT-65, adds 3’A overhang |
| JA-AA-807 | ccctgttctaatacttgatccagattatatcctg | Oligo #1, Tm 60C (70C salt-adjusted). Antisense to nanoluc. |
| JA-AA-808 | tccatcaaacactgctattccttcatacgg | Oligo #2, Tm 60C (70C salt-adjusted). Antisense to nanoluc. |
| JA-LT-33 | /5Phos/<br>GTATCGTGTAGAGACTGCGTAGG<br>AAGGATTCATTCCCACGGTAACAC<br>GCAACGAAGACAAACCGC | RT primer for nanoluc, adds a site for PCR amplification. |
| JA-LT-47 | /5Phos/<br>GTATCGTGTAGAGACTGCGTAGG | Forward primer for amplifying nanoluc cDNA generated by JA-LT-33 |
| JA-LT-48 | GCGGtTgtCtgTTCCgCTCT | Reverse primer for amplifying nanoluc cDNA |
| JA-LT-45 | TAATACGACTCACTATAGGGGAATTG<br>TGAGCGGtTgtCtgTTCCgCTCTAGAA<br>ATAATTTTGTTTAACTTTAAtAAGGAG<br>gTATACATATGgcatgcCAcCATCATCAc<br>CATCATACAACCACTGGaTCGtcaGG<br>aGTaTTtACAtTaGAAGATTTtGTaGGG<br>GAtTGGaGACAGACAGCaGGaTAtAAt<br>CTGGAtCAAGTatTaGAACAGGGAGG<br>aGTGTCatcaTTGTTTCAGAATtTaGG | nanoluc, synonymously recoded to increase adenosine content |

| | |
| --- | --- |
| | GGTGTCaGTAACaCCGATaCAAAGG<br>ATaGTaCTGtcaGGaGAAAATGGGCT<br>GAAGATaGAtATaCATGTaATaATaCCG<br>TATGAAGGaCTGtcaGGaGAtCAAATG<br>GGaCAGATaGAAAAAATaTTTAAGGT<br>GGTGTAtCCaGTGGATGATCATCAtTT<br>TAAGGTGATaCTGCAtTATGGaACAC<br>TGGTAATaGAtGGGGTaACGCCGAAt<br>ATGATaGAtTATTTtGGACGGCCGTAT<br>GAAGGaATaGCaGTGTTtGAtGGaAA<br>AAAGATaACaGTAACAGGGACaCTG<br>TGGAAtGGaAAtAAAATaATaGAtGAGa<br>GaCTGATaAAtCCaGAtGGaTCaCTGC<br>TGTTtaGAGTAACaATaAAtGGAGTGA<br>CaGGaTGGCGGCTGTGtGAAaGaATa<br>CTGGCGTAAGATggaCTTTTTCCCTC<br>TGCCAAAAATTATGGGGACATCATG<br>AAGCCCCTTGAGCATCTGACTTCTG<br>GCTAATAAtGGcggTTTgTcTTCgTTGC |

**Table S2: Gaussian Fits to Inter-edit Distance Frequencies for HSMM Training**

| Experiment | Library | $\mu$ (nt) | $\sigma$ (nt) | $R^2$ |
| --- | --- | --- | --- | --- |
| Polysome Footprinting | -3AT Rep1 | 56.3 | 13.61 | 0.9465 |
| Polysome Footprinting | -3AT Rep2 | 50.49 | 11.22 | 0.9366 |
| Polysome Footprinting | +3AT Rep1 | 53.44 | 15.06 | 0.8476 |
| Polysome Footprinting | +3AT Rep2 | 48.4 | 13.21 | 0.8656 |
| Control for Polysome Footprinting | Ribosome-less Rep1 | 52.16* | 13.28 * | - |
| Oligo Footprinting | Oligo Footprinting | 33.73 | 6.12 | 0.330** |

*Ribosome-less sample fit failed in the absence of a ribosome occupancy signal, parameters are an average of the other polysome footprinting fits.

**The lower $R^2$ for oligo footprinting reflects higher overall editing efficiency in that experiment and the noise from restriction to a single reporter transcript, in contrast to the transcriptome-wide fit in polysome footprinting libraries that averages across such noise.
